# Age-Related Changes in Functional Connectivity During Audiovisual Narrative Speech Perception in Typical Development and Autism Spectrum Disorder

**DOI:** 10.64898/2026.12.23.775332

**Authors:** Tianming Guo, John J. Foxe, Sophie Molholm, Lars A. Ross

**Affiliations:** The Frederick J. and Marion A. Schindler Cognitive Neurophysiology Laboratory The Ernest J. Del Monte Institute for Neuroscience Department of Neuroscience University of Rochester School of Medicine and Dentistry Rochester, New York 14642, USA; Department of Imaging Sciences, University of Rochester Medical Center University of Rochester School of Medicine and Dentistry Rochester, New York 14642, USA; The Cognitive Neurophysiology Laboratory Departments of Pediatrics and Neuroscience Albert Einstein College of Medicine & Montefiore Medical Center Bronx, New York 10461, USA

**Keywords:** ASD, multisensory integration, brain networks, crossmodal, brain development, functional magnetic resonance imaging

## Abstract

Audiovisual speech perception relies on functional coordination among distributed auditory, visual, multisensory, and higher-order language regions. Although atypical multisensory speech processing has been reported in autism spectrum disorder (ASD), relatively little is known about the functional organization of these networks during naturalistic speech perception or how it varies with age and autism symptom severity. Using functional magnetic resonance imaging (fMRI), we examined functional connectivity (FC) during the perception of a continuous narrative presented under auditory-only, visual-only, synchronous audiovisual, and asynchronous audiovisual conditions. The sample included 100 participants aged 7-63 years, comprising 63 typically developing (TD) individuals and 37 individuals with ASD. We characterized FC associated with audiovisual gain in TD adults and examined diagnostic group differences, age-related associations, and relationships with autism symptom severity. In TD adults, AV-gain was associated with increased FC between bilateral superior temporal and occipital regions, accompanied by decreased connectivity among medial occipital regions. Primary cluster-level analyses revealed no significant diagnostic group differences, although an exploratory connection-level analysis identified greater FC between left Heschl’s gyrus and left precentral gyrus in TD participants. Across 99 of 100 participants, increasing age was associated with widespread decreases in FC during audiovisual speech processing involving sensorimotor, frontal, temporal, cerebellar, and higher-order association regions, alongside a localized increase among left auditory-temporal regions. No significant Age-by-Diagnosis interactions or associations with autism symptom severity were identified. These findings suggest that age-related variation in functional coordination among distributed brain regions is a prominent feature of naturalistic audiovisual speech processing. The observed patterns are compatible with developmental differentiation of functional networks.

## Background

Autism Spectrum Disorder is a neurodevelopmental disorder characterized by deficits in social communication, social interaction, and repetitive behaviors (American Psychiatric Association, 2013). Among the defining clinical characteristics of ASD, differences in social communication are especially relevant to everyday functioning. These differences can involve the perception and use of verbal and nonverbal social cues, including prosody, facial expression, and eye gaze (Klin et al., 2002; Shriberg, 2001). Because these cues typically occur together, effective social communication depends not only on interpreting auditory or visual signals in isolation, but also on combining them in a temporally coordinated and meaningful way.

This ability to combine information across sensory modalities is referred to as multisensory integration (MSI), the process by which signals from different sensory channels are combined to support more accurate, efficient, and adaptive perception and behavior (Stein & Meredith, 1993; Stein et al., 1989). Audiovisual speech perception is a particularly important example of MSI, as it requires listeners to integrate vocal information with visual articulatory cues as speech unfolds in real time (Calvert et al., 2000; Peelle & Sommers, 2015; Sumby & Pollack, 1954; van Wassenhove, 2005). Studies have shown that ASD is associated with atypical sensory processing, including hyper- or hyposensitivity to sound, light, and touch (Frith, 1992; Kanner, 1943). These sensory differences have been increasingly recognized as an important part of the autistic phenotype because they can influence how individuals with ASD perceive and respond to the environment (American Psychiatric Association, 2013; Beker et al., 2018; Brandwein et al., 2013; Feldman et al., 2018; Foss-Feig et al., 2010; Irwin et al., 2023; Irwin et al., 2011; Schaaf et al., 2025; Stevenson et al., 2014; Woynaroski et al., 2013). Such differences may have important implications for speech perception and language development, as children with ASD have been shown to derive less benefit from visual speech cues than typically developing peers, particularly under challenging listening conditions (Foxe et al., 2015; Stevenson et al., 2016; Vanneau et al., 2025; Woynaroski et al., 2013). Thus, understanding audiovisual speech processing in ASD is critical for characterizing mechanisms that may contribute to behavioral differences in everyday communication. Because audiovisual speech perception depends on coordination among distributed auditory, visual, multisensory, language, and higher-order association regions (Beauchamp et al., 2004; Calvert et al., 2000; Okada et al., 2013; Peelle & Sommers, 2015; Peelle et al., 2022; Ross et al., 2007; Sommers, 2021; van Wassenhove, 2013; Venezia et al., 2016), a comprehensive account of its neural organization requires examining not only regional responses but also the functional interactions among these regions.

Much of the existing literature on MSI in ASD has relied on highly controlled stimuli, including isolated syllables, single words, and McGurk-type paradigms (Foxe et al., 2015; Irwin et al., 2023; Irwin et al., 2011; McGurk, 1976; Megnin et al., 2012; Smith & Bennetto, 2007; Stevenson et al., 2014). While these approaches have been valuable for isolating basic multisensory mechanisms, they do not fully capture the demands of everyday communication in which speech unfolds continuously and must be interpreted in a rich perceptual and semantic context. Naturalistic audiovisual narratives provide an important complement to these traditional paradigms by engaging sustained attention, language comprehension, and the processing of socially relevant auditory and visual cues in a more ecologically representative setting (Just et al., 2004; Kana et al., 2006; Lahnakoski et al., 2012; Lee et al., 2017; Speer, 2009).

In a recent functional magnetic resonance imaging (fMRI) study from our laboratory (Ross et al., 2022), we examined neural responses during the perception of naturalistic audiovisual speech among typically developing adult participants, and observed audiovisual enhancement across superior temporal, semantic, sensory, and subcortical regions, demonstrating the distributed nature of neural responses to continuous audiovisual speech. Building on these findings, Ross et al. (2024) compared audiovisual speech enhancement between age-matched ASD and TD participants. Although no group differences were observed within key multisensory or semantic regions, individuals with ASD exhibited greater blood oxygen level-dependent (BOLD) responses in medial frontal and precuneus regions during audiovisual speech perception. In a subsequent analysis, Ross et al. (2026) identified a negative association between ASD symptom severity and BOLD responses associated with audiovisual gain (AV-gain) in left dorsal speech-language regions. Together, these findings suggest that neural responses to audiovisual speech differ between ASD and TD individuals and that some aspects of audiovisual speech processing vary with autism symptom severity.

However, activation analyses alone cannot determine how these multisensory regions interact during audiovisual speech perception. Functional connectivity (FC) provides one approach for addressing this coordination by assessing temporal correlations in BOLD activity between spatially distinct brain regions (Peelle et al., 2022; Sommers, 2021). Prior task-based FC studies in ASD have reported atypical connectivity during language comprehension, as well as during the processing of socially relevant information, but these domains have typically been examined separately (Just et al., 2004; Kana et al., 2006; Kleinhans et al., 2008). Thus, the FC mechanisms supporting naturalistic audiovisual speech integration in ASD remain largely unexplored.

In the current study, we investigated the FC underlying the perception of a naturalistic audiovisual narrative in a subsample of participants from the previous dataset (Ross et al., 2022; Ross et al., 2024; Ross et al., 2026). Participants viewed a continuous narrative presented in four conditions: auditory alone (A), visual alone (V), synchronous audiovisual (AV), and asynchronous audiovisual (AVa). Our analyses addressed four primary objectives: We first examined FC associated with AV-gain in typically developing (TD) adults, quantified as the difference in FC between the synchronous audiovisual (AV) and the auditory-alone (A) conditions (AV > A). Based on prior evidence that audiovisual speech processing engages distributed auditory, visual, multisensory, and higher-order association regions (Beauchamp et al., 2004; Calvert et al., 2000; Okada et al., 2013; Peelle & Sommers, 2015; Peelle et al., 2022; Sommers, 2021; van Wassenhove, 2013; Venezia et al., 2016), we hypothesized that AV-gain would be associated with increased FC between cortical auditory and visual regions, as well as cortical multisensory regions, particularly the bilateral superior temporal sulcus and gyrus (STS/G).

Second, we compared FC associated with both AV-gain and AV processing between age-matched TD and ASD participants. We hypothesized that TD participants would show stronger connectivity than ASD participants among the cortical regions supporting audiovisual speech perception.

Third, we investigated age-related differences in FC associated with AV-gain and AV speech processing. We initially examined associations between age and FC across the full sample while controlling for diagnosis, followed by analyses testing whether these associations differed between TD and ASD participants. Previous studies have demonstrated developmental changes in audiovisual speech perception and suggested that multisensory speech processing differences in ASD may diminish during adolescence (Beker et al., 2018; Foxe et al., 2015; Ross et al., 2011). Based on these findings, we hypothesized that age-related changes in FC among audiovisual speech processing regions would differ between groups.

Finally, we examined whether autism symptom severity was associated with FC during AV-gain and AV speech processing. Motivated by our previous observation of negative associations between symptom severity and BOLD responses associated with AV-gain (Ross et al., 2026), we conducted exploratory whole-brain ROI-to-ROI analyses to investigate whether individual differences in symptom severity were related to the functional organization of audiovisual speech networks. We expected greater symptom severity to be associated with reduced FC among regions previously implicated in audiovisual speech perception.

## Methods Participants

The analysis included 100 participants aged 7 to 63 years. Figure 1 shows the age distributions of the TD and ASD groups. Data from 35 participants (12 ASD adults, 13 ASD children, 3 TD adults, and 7 TD children) were excluded from the analysis primarily due to technical issues, excessive motion or poor denoising results. Among the 100 participants, 63 were typically developing participants (age range: 7-63 years; *M* = 23.02; *SD* = 9.48), and 37 were persons with autism spectrum disorder (age range: 9-49 years; *M* = 20.41; *SD* = 10.46). All participants had normal or corrected-to-normal vision and had hearing within normal limits. Participants were screened for normal hearing using audiometric threshold evaluation (below 25 dB HL for 500, 1000, 2000, 4000 Hz) performed on both ears using a Beltone Audi-ometer (Model 112). The study was approved by the Institutional Review Board of the Albert Einstein College of Medicine and all procedures were conducted in accordance with the tenets of the Declaration of Helsinki. Written informed consent was obtained from the participant or parent/legal guardian. Assents appropriate for age and developmental levels were obtained from all participants.

**Figure 1.**
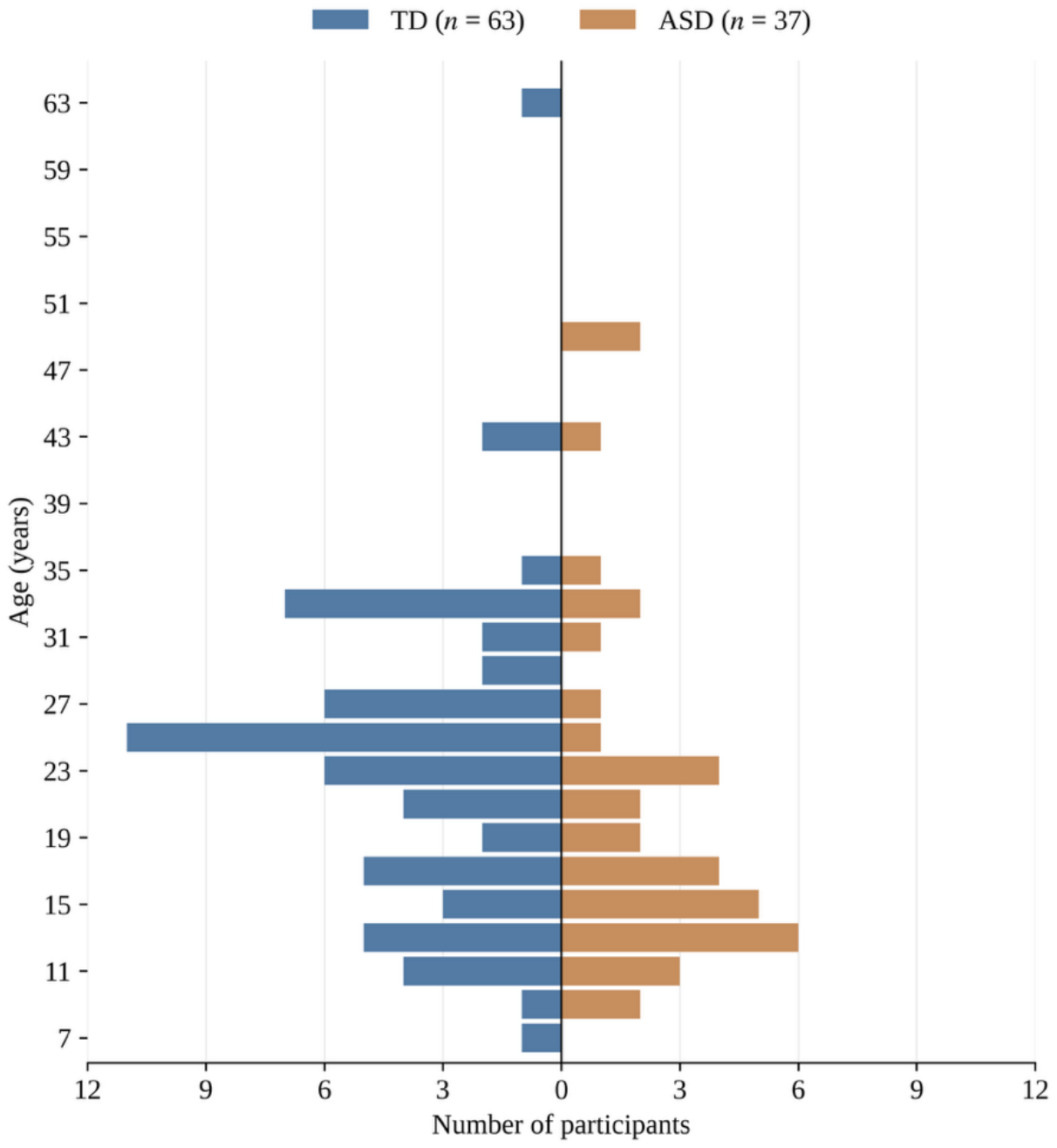
Age distribution by group.

Participants were excluded if they had a history of psychiatric, educational, attentional or other developmental difficulties as assessed by a history questionnaire and were also excluded if their parents endorsed six or more items of inattention or hyperactivity on a DSM-IV checklist for attention deficit disorder (with and without hyperactivity). Diagnoses of ASD were confirmed by a trained clinical psychologist using the Autism Diagnostic Interview-Revised (ADI-R) (Lord, 1994) and the Autism Diagnostic Observation Schedule (ADOS-2) (Lord & DiLavore, 2000) along with expert clinical judgment.

Of the total 100 participants, intelligence quotient measures were available for 52 individuals, including 20 TD participants and 32 ASD participants. The full-scale (FSIQ) intelligence quotient scores were assessed in 52 participants. Verbal (VIQ) and performance (PIQ) intelligence quotients were assessed in all 20 TD participants and 30 ASD participants, as 2 ASD participants had FSIQ scores but did not have VIQ or PIQ scores (see Table 1). Intelligence was assessed using the Wechsler Abbreviated Scale of Intelligence (WASI) and the Wechsler Abbreviated Scale of Intelligence – second edition (WASI-II). FSIQ scores were assessed with either the WASI or WASI-II (5 TD and 3 ASD participants completed the WASI-II), whereas all VIQ and PIQ were assessed with the WASI-II.

**Table 1.**
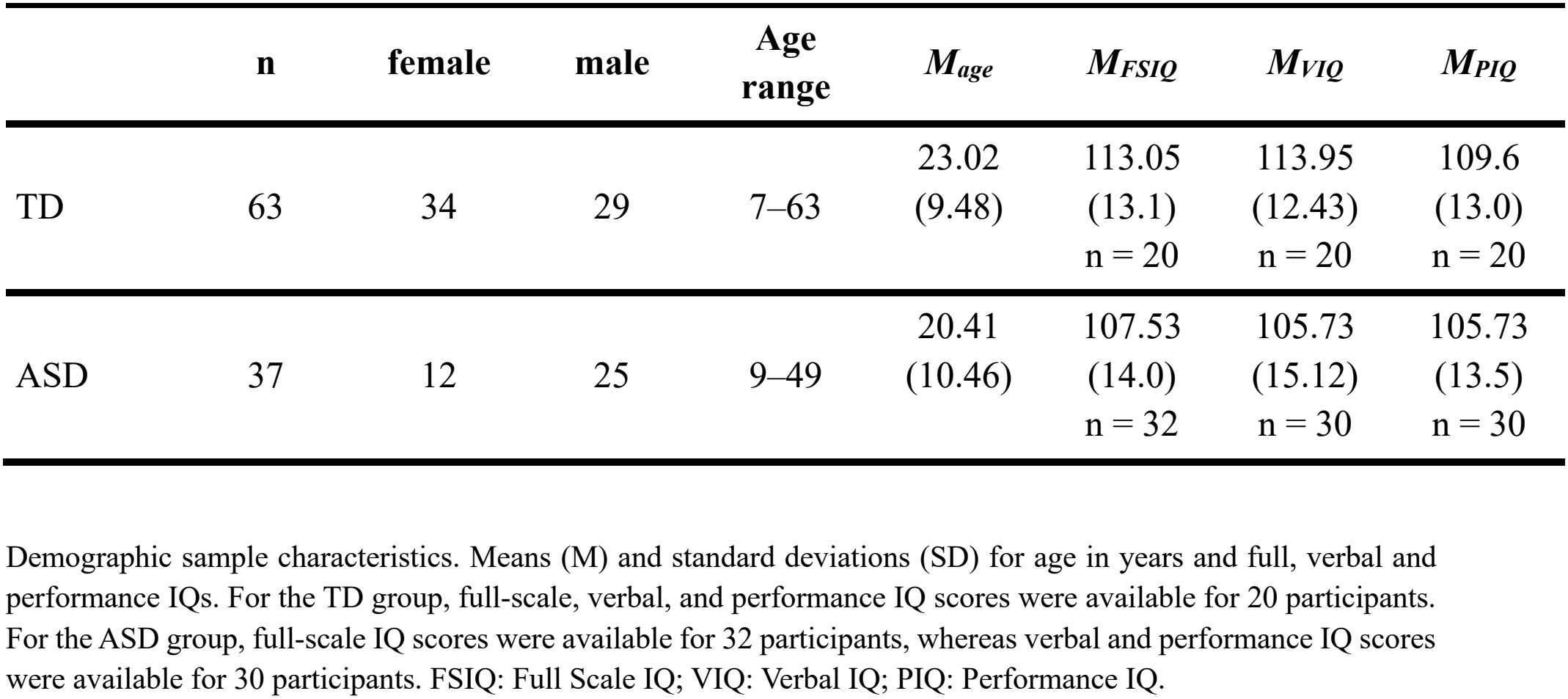
Sample demographics.

|  | **n** | **female** | **male** | **Age range** | ***M<sub>age</sub>*** | ***M<sub>FSIQ</sub>*** | ***M<sub>VIQ</sub>*** | ***M<sub>PIQ</sub>*** |
|---|---|---|---|---|---|---|---|---|
| TD | 63 | 34 | 29 | 7–63 | 23.02<br>(9.48) | 113.05<br>(13.1)<br>n = 20 | 113.95<br>(12.43)<br>n = 20 | 109.6<br>(13.0)<br>n = 20 |
| ASD | 37 | 12 | 25 | 9–49 | 20.41<br>(10.46) | 107.53<br>(14.0)<br>n = 32 | 105.73<br>(15.12)<br>n = 30 | 105.73<br>(13.5)<br>n = 30 |

Means (M) and standard deviations (SD) for age in years and full, verbal and performance IQs. For the TD group, full-scale, verbal, and performance IQ scores were available for 20 participants. For the ASD group, full-scale IQ scores were available for 32 participants, whereas verbal and performance IQ scores were available for 30 participants. FSIQ: Full Scale IQ; VIQ: Verbal IQ; PIQ: Performance IQ.

## Magnetic resonance imaging

Imaging data were acquired using a 3.0 Tesla Philips Achieva TX scanner with a 32-channel head coil. A T1-weighted whole-head anatomical volume was obtained using a 3D magnetization-prepared rapid gradient-echo (MP-RAGE) sequence (echo time [TE] = 3.7 ms, repetition time [TR] = 8.2 ms, flip angle [FA] = 8 degrees, voxel size = 1 ×1 × 1 mm, matrix = 256 × 256, FOV = 256 × 256 mm, number of slices = 220). T2*-weighted functional scans were acquired using gradient echo-planar imaging (EPI). This acquisition covered the whole brain excluding inferior aspects of the cerebellum below the horizontal fissure (axial acquisition in ascending order, TE = 20 ms, TR = 2000 ms, FA = 90 degrees, voxel size = 1.67 × 1.67 × 2.30 mm, matrix= 144 × 144, FOV = 240 × 240 mm, number of slices per volume = 50, total number of volumes = 158 [run1] + 172 [run2] + 146 [run 3]).

## fMRI task

Participants viewed a video recording of an adult female speaker reading “*The Lorax*” by Dr. Seuss, a children’s story addressing economic and environmental issues. The speaker was a Caucasian actor who spoke directly into the camera (0-degree angle), creating the impression of directly speaking to a listener with continuous eye contact. The mouth of the speaker was located approximately at the center of the screen. The video was recorded in a quiet, well-lit room with the actor standing in front of a plain gray background at the center of the screen with only her head and torso visible. Because the study was designed to investigate MSI processes across development, a children’s story was selected to ensure that the stimulus was appropriate for children while still appealing to participants of all ages.

The video of the story (lasting 14 min 38s) was segmented into sections of varying length ranging from 8 to 22 s. The frame rate of the video recordings was 29 frames per second. Each section was randomly assigned for each participant to one of four conditions: auditory-alone (A), visual (V), synchronous audiovisual (AV), and asynchronous audiovisual (AVa). As such, block length is a random variable that is not associated with a given condition. During the A and V conditions the auditory and visual-alone stimuli were presented, respectively. During the A condition, an unedited still image of the speaker looking directly into the camera with a neutral facial expression was presented and participants were told to look at the picture while listening to the story. The AV and AVa conditions presented both the auditory and visual stimuli, but in the AV condition, the two inputs were presented in synchrony whereas in the AVa conditions, the visual input was delayed by 400 ms relative to the timing of the auditory input such that the audio and video were clearly misaligned (this latter condition was not considered in this study).

The full story was presented in three runs of 4 min 50 s, 5 min 20 s, and 4 min 28 s, respectively. Participants were instructed to follow the whole story carefully regardless of the changing presentation mode. The story in each run was followed by a resting period during which a screen containing a sign saying "please relax" was presented briefly and disappeared, leaving only a blank screen. Participants were asked to rest during this period with their eyes open. The resting period lasted 18, 16 and 16 s for the respective three runs without rest periods between blocks.

Throughout the whole magnetic resonance imaging (MRI) session, participants wore foam earplugs to attenuate the scanner noise and MR-compatible headphones (the Serene Sound system; Resonance Technology, Inc.) through which the auditory stimuli were presented (bit rate: 1536 kbps; sample rate: 48000 kHz). The SPL of the headphones was kept constant in the range of 90– 95 dB across the participants who reported this volume to be audible and comfortable. Participants wore MR-compatible glasses (the VisuaStim Digital system; Resonance Technology, Inc.) through which the visual stimuli were delivered at a refresh rate of 60 Hz. An eye tracker (the MReyetracking system; Resonance Technology, Inc.) was mounted inside the glasses and used to monitor that participants’ eyes were open and watching the video throughout the task.

## fMRI analysis

### Preprocessing

All imaging data were preprocessed, denoised, and analyzed in the Statistical Parametric Mapping (SPM25) software (Wellcome Trust Centre for Neuroimaging; http://www.fil.ion.ucl.ac.uk/spm) and in CONN connectivity toolbox V25 (Whitfield-Gabrieli & Nieto-Castanon, 2012). Functional data were first realigned using SPM realign & unwarp procedure, where all scans were co-registered to a reference image (first scan of the first session) using a least squares approach and a six-parameter (rigid body) transformation, and resampled using b-spline interpolation to correct for motion and magnetic susceptibility interactions. Slice-timing correction (STC) was performed using SPM25, with sinc interpolation used to temporally shift each slice’s time series so that all slices within a volume were aligned to a common reference time corresponding to the middle slice acquisition.

Outlier detection was then conducted using the ART Outlier Detection toolbox to identify potential outlier volumes with framewise displacement greater than 0.5 mm or global BOLD signal changes greater than 3 standard deviations. A reference functional image was computed for each subject by averaging all non-outlier scans, and this mean BOLD reference image was then used for functional normalization to standard MNI space. Meanwhile, the anatomical T1-weighted image was normalized separately and segmented into gray matter, white matter, and CSF tissues using the SPM segmentation and normalization procedures with the default IXI-549 tissue probability map template.

### Denoising

Functional data were denoised to reduce physiological noise, motion-related artifacts, task effects, and other nuisance effects using the anatomical component-based noise correction procedure (aCompCor) implemented in CONN. In this procedure, CompCor components were estimated from white matter and CSF signals within each subject’s eroded segmentation masks. These masks were generated by shrinking the tissue masks slightly inward to reduce partial-volume contamination from adjacent gray matter voxels. Within these masks, the mean BOLD signal was removed, and the principal components explaining the greatest remaining variance were estimated. The denoising model included 5 principal components derived from white matter signal, 5 principal components derived from CSF signal, 6 realignment parameters and their first-order temporal derivatives (12 regressors total), scrubbing regressors identifying outlier volumes, task effects and their first-order temporal derivatives (12 factors), and linear trends (2 factors) within each functional run. These nuisance effects were removed from the BOLD signal using multiple linear regression, and the residual BOLD time series were then high-pass filtered at 0.01 Hz.

### First-level analysis

First-level ROI-to-ROI connectivity analyses were estimated to characterize functional connectivity patterns across regions of interest. ROIs were defined using the Harvard-Oxford cortical and subcortical atlases. Because functional acquisition did not include signal from the inferior aspects of the cerebellum below the horizontal fissure, seven cerebellar ROIs and the brainstem were excluded, leaving a total of 124 ROIs for analysis. Condition-specific ROI-to-ROI connectivity was estimated using a weighted general linear model (weighted-GLM). For each experimental condition, individual scans were weighted by a condition-specific boxcar function convolved with the SPM canonical hemodynamic response function and rectified. FC strength between each pair of ROIs was defined separately and represented by Fisher z-transformed bivariate correlation coefficients, modeling the association between their mean BOLD signal time series.

### Group-level analyses

All group-level ROI-to-ROI analyses were conducted in CONN using the second-level General Linear Model framework, followed by Threshold-Free Cluster Enhancement (TFCE) and family-wise error correction for multiple comparisons (Nieto-Castanon, 2020; Smith, 2009; Whitfield-Gabrieli & Nieto-Castanon, 2012). For each ROI pair, hereafter referred to as a connection, a separate GLM was estimated across subjects using the Fisher’s Z-transformed connectivity value for that specific connection as the dependent variable. Predictors were specified according to the corresponding analysis model. Depending on the model, our predictors included condition contrasts, Diagnosis, Age, or symptom severity. The details of each model are described later. Repeating the GLM estimation across all connections within each analysis model yielded a matrix of *t-* or *F-*statistics representing the effect of interest(s) across the full ROI-to-ROI connectivity matrix.

Following estimation of the second-level GLMs, statistical inference was performed on the resulting ROI-to-ROI test-statistic matrices using threshold-free cluster enhancement (TFCE;(Smith, 2009), as implemented in CONN (Nieto-Castanon, 2020). This approach evaluates individual connections while incorporating information about the statistical strength and extent of neighboring connections in the matrix. In this context, a cluster refers to a group of adjacent connections in the ROI-to-ROI matrix rather than a spatially contiguous group of brain regions or an independently defined functional network. This approach was adopted because audiovisual speech processing is supported by distributed networks involving sensory, perceptual, speech/language, and higher-order association regions (Ross et al., 2022). Accordingly, FC associated with AV-gain and the AV condition may involve distributed patterns across multiple connections rather than isolated connections between individual regions. To establish a meaningful neighborhood structure for TFCE, ROIs were ordered using CONN’s hierarchical clustering procedure with optimal leaf ordering (Bar-Joseph, 2001; Nieto-Castanon, 2020). This procedure arranges ROIs according to their similarity, placing more closely related ROIs nearer to one another in the matrix and thereby establishing the neighborhood structure used for TFCE-based inference.

TFCE was applied to the ordered test-statistic matrix to calculate an enhanced test statistic for each connection (Smith, 2009). Rather than imposing a single cluster-forming threshold, TFCE evaluates the matrix across a range of statistical thresholds. At each threshold, neighboring suprathreshold connections are treated as connected sets, and their extent is considered together with the magnitude of the underlying test statistics. TFCE scores are calculated by integrating these contributions across thresholds. Consequently, a connection receives a higher TFCE score when it exhibits a larger test statistic, belongs to a more extensive set of neighboring connections with elevated test statistics, or both. Importantly, TFCE scores reflect statistical evidence rather than the magnitude of the underlying FC effects. This approach enhances spatially extended patterns of statistical evidence within the connectivity matrix without requiring an arbitrary cluster-forming threshold.

Statistical significance was assessed using permutation-based inference with family-wise error (FWE) correction. A null distribution of the maximum TFCE statistic across connections was generated using 1,000 permutations under the null hypothesis. Observed TFCE scores were compared against this distribution to obtain FWE-corrected *p*-values, with significance defined as *p-*FWE < 0.05. For visualization and reporting, significant connections that were adjacent in the ordered matrix were grouped into clusters. These clusters represent sets of connections exhibiting statistically significant effects within the matrix-defined neighborhood structure and should not necessarily be interpreted as independently identified functional networks.

For the GLM models that did not yield significant effects under the primary TFCE-based FWE correction procedure, we conducted secondary exploratory analyses at the individual-connection level. That is, for each corresponding GLM, the test statistic was evaluated separately for every connection. The resulting connection-level *p*-values were then corrected for multiple comparisons across all tested connections using false discovery rate (FDR) correction. This analysis was used to examine whether the effect of interest was present at the level of specific connections, despite the absence of broader cluster-level effects across sets of functionally similar ROIs. Thus, these analyses provided secondary connection-level effects when the primary cluster-enhanced inference did not identify significantly distributed connectivity patterns. Findings from connection-wise FDR analyses are reported as exploratory and therefore to be interpreted with caution.

### Analysis strategy

our analysis strategy consisted of a series of planned contrasts across experimental conditions, age and groups, all evaluated using the TFCE-based permutation procedure with family-wise error correction described above. Details of each analysis model are described below.

Our first aim was to examine FC associated with audiovisual gain (AV-gain) during naturalistic narrative speech perception. Prior work has shown that visual articulatory information can enhance auditory speech perception and modulate FC across distributed visual, auditory, and speech/language regions (Peelle et al., 2022; Ross et al., 2022). Accordingly, we focused on neurotypical adults and compared whole-brain FC during AV condition and FC during auditory-alone condition (AV-A; *n* = 43; age range: 19 – 63). This contrast tested whether and how the addition of visual speech information to auditory narrative speech modulated coordinated activity across cortical multisensory speech regions.

Second, we assessed whether ASD is associated with altered FC in networks underlying MSI in AV narrative speech perception. To address this question, we examined group differences in FC associated with both AV-gain and AV condition. The AV-gain contrast examined group differences in FC associated with the addition of visual speech information to auditory narrative speech, whereas the AV condition examined group differences in FC during naturalistic audiovisual speech perception. For this analysis, we compared whole-brain FC associated with both AV-gain and AV between 37 age-matched TD and 37 age-matched ASD participants (age range: 7 – 49 years).

Third, we examined age-related effects in FC associated with AV-gain and AV speech processing across the full sample while controlling for diagnosis. Because the present dataset included a relatively large sample spanning a broad age range from childhood to mid adulthood, this analysis provided an opportunity to characterize age-related variations in FC associated with audiovisual speech processing. This analysis was further motivated by prior behavioral evidence showing altered developmental changes in audiovisual speech perception among ASD individuals (Beker et al., 2018; Foxe et al., 2015; Ross et al., 2011). One 63-year-old TD adult was excluded from age-related analyses because their age was substantially outside the range of the remaining participants. Therefore, age-related analyses were conducted in the remaining participants (*N* = 99), with diagnosis included as a covariate. We further examined whether age-related FC patterns differed between the TD and ASD groups. This analysis was motivated by prior evidence suggesting that multisensory speech-processing differences in ASD may be most pronounced during childhood and may ameliorate during adolescence (Beker et al., 2018; Foxe et al., 2015; Ross et al., 2011). To test whether age-related FC trajectories differed by diagnosis, we constructed a second-level general linear model in the age-matched subsample that included Age, Diagnosis, and the Age × Diagnosis interaction term.

Finally, we examined whether ASD symptom severity was associated with FC during AV narrative speech perception within the ASD group. This analysis was motivated by prior findings showing that greater ASD symptom severity was associated with reduced BOLD responses in multisensory speech-processing regions during AV speech perception, as well as poorer behavioral word-recognition performance under AV speech conditions (Ross et al., 2026). Therefore, among ASD participants with Calibrated Severity Scores (CSS; *n* = 30), we tested whether CSS was associated with FC during AV-gain and the AV condition.

## Results

### Functional Connectivity Associated with AV-gain in TD Adults

In the TD adult group (*n* = 43), significant FC associated with AV-gain was organized into four significant clusters, all presented in Figure 2. Positive effects indicated greater FC during AV condition than during A condition, whereas negative effects indicated lower FC during AV than during A condition. TFCE values represent cluster-enhanced test statistics, with statistical significance assessed using permutation-based FWE-corrected *p*-values. Connection-level statistics for all ROI-to-ROI connections within each cluster are provided in Supplementary Table 1.

**Figure 2.**
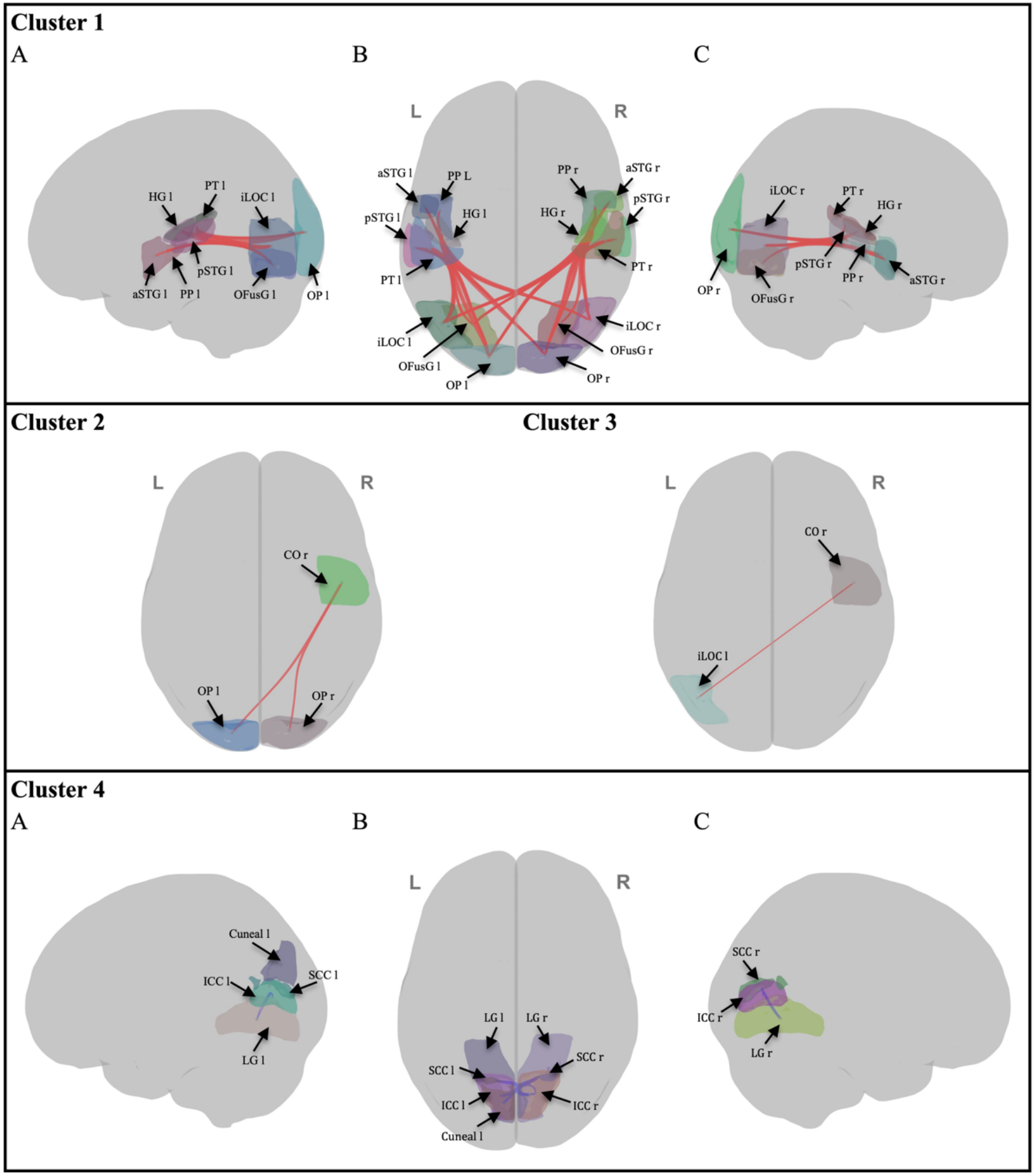
Significant functional connectivity associated with AV-gain in TD adults

Cluster 1 showed greater FC during AV than during A condition between bilateral superior temporal regions and bilateral occipital/lateral occipital regions (Cluster 1A–C; TFCE = 317.19, *p*-FWE < 1.0 × 10⁻⁷). Within this cluster, the strongest cluster-level statistical evidence involved connections between bilateral superior temporal regions—including the posterior superior temporal gyri, Heschl’s gyri, and bilateral planum temporale—and left occipital regions, particularly the occipital pole and inferior division of the lateral occipital cortex.

Clusters 2 and 3 also showed greater FC during AV than during A condition, and both clusters involved the right central opercular cortex. Cluster 2 consisted of connections between the right central opercular cortex and bilateral occipital cortices (TFCE = 81.88, *p*-FWE = 0.020), whereas Cluster 3 included a single connection between the right central opercular cortex and the inferior division of the left lateral occipital cortex (TFCE = 73.14, *p*-FWE = 0.037). Cluster 4 showed significantly lower FC during AV than during A condition among several occipital regions, including the left cuneal cortex, bilateral supracalcarine cortex, bilateral intracalcarine cortex, and bilateral lingual gyrus (Cluster 4 A–C; TFCE = 71.33, *p*-FWE = 0.042).

### Differences between TD and ASD groups in FC associated with AV-gain and AV processing

In the age-matched TD and ASD subsample (*n* = 74), the primary TFCE-based cluster-level analysis did not identify significant group differences in FC associated with either AV-gain or the AV condition. We therefore conducted a secondary exploratory connection-level analysis using FDR correction across all ROI-to-ROI connections. This analysis identified a significant group difference in FC associated with AV-gain (Figure 3). Specifically, the TD group showed greater FC between left Heschl’s gyrus and the left precentral gyrus than the age-matched ASD group (TD > ASD: *t*_(72)_ = 5.00, *p*-FDR = 0.029). Our exploratory analysis found no evidence for differences in the AV condition.

**Figure 3.**
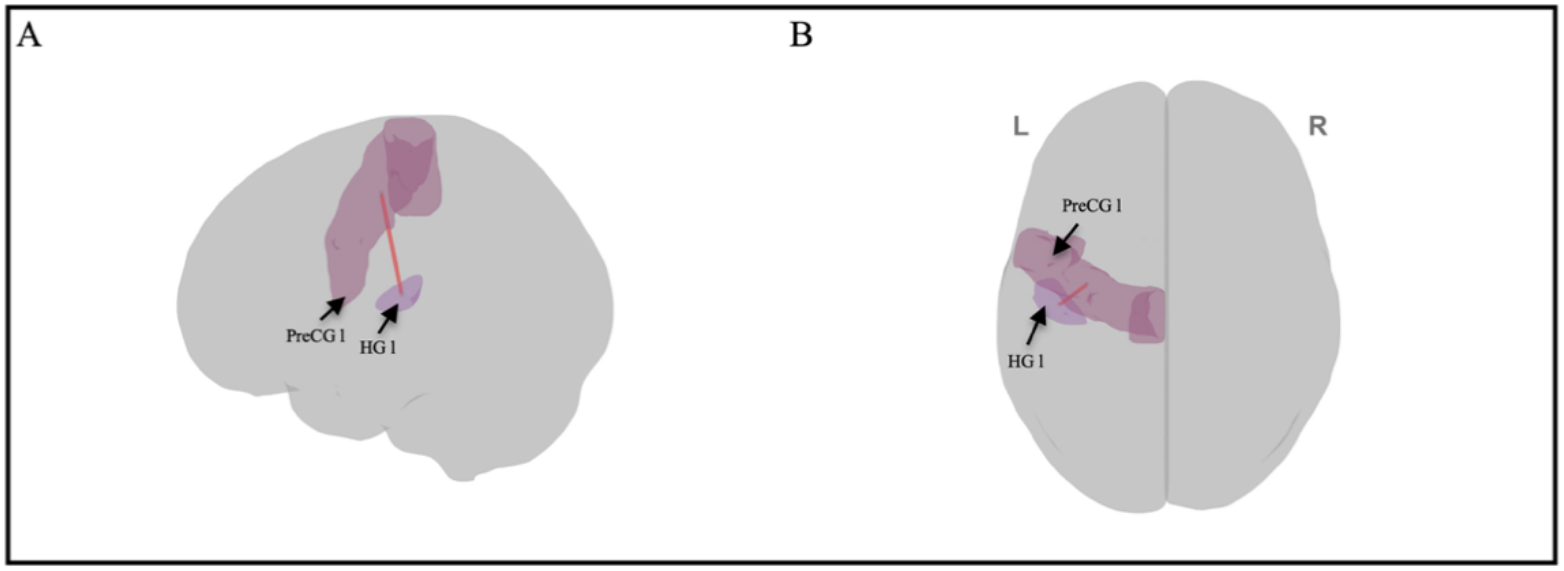
Group differences in functional connectivity associated with AV-gain

### Effects of age

In this analysis (*n* = 99), we examined age-related differences in FC associated with AV and AV-gain conditions while controlling for diagnosis. Significant age-related effects were identified for the AV condition, with eight clusters showing significantly decreased FC with increasing age and one cluster showing significantly increased FC (Figure 4). No significant age-related effects were identified for AV-gain. Overall, age-related decreases were observed across distributed sensorimotor, cerebellar/vermal, parietal, frontal, posterior cingulate, precuneus, occipital, and temporal association regions. In contrast, the only age-related increase involved FC among left auditory and anterior temporal speech-related regions, including left Heschl’s gyrus, left planum polare, and the left temporal pole.

**Figure 4.**
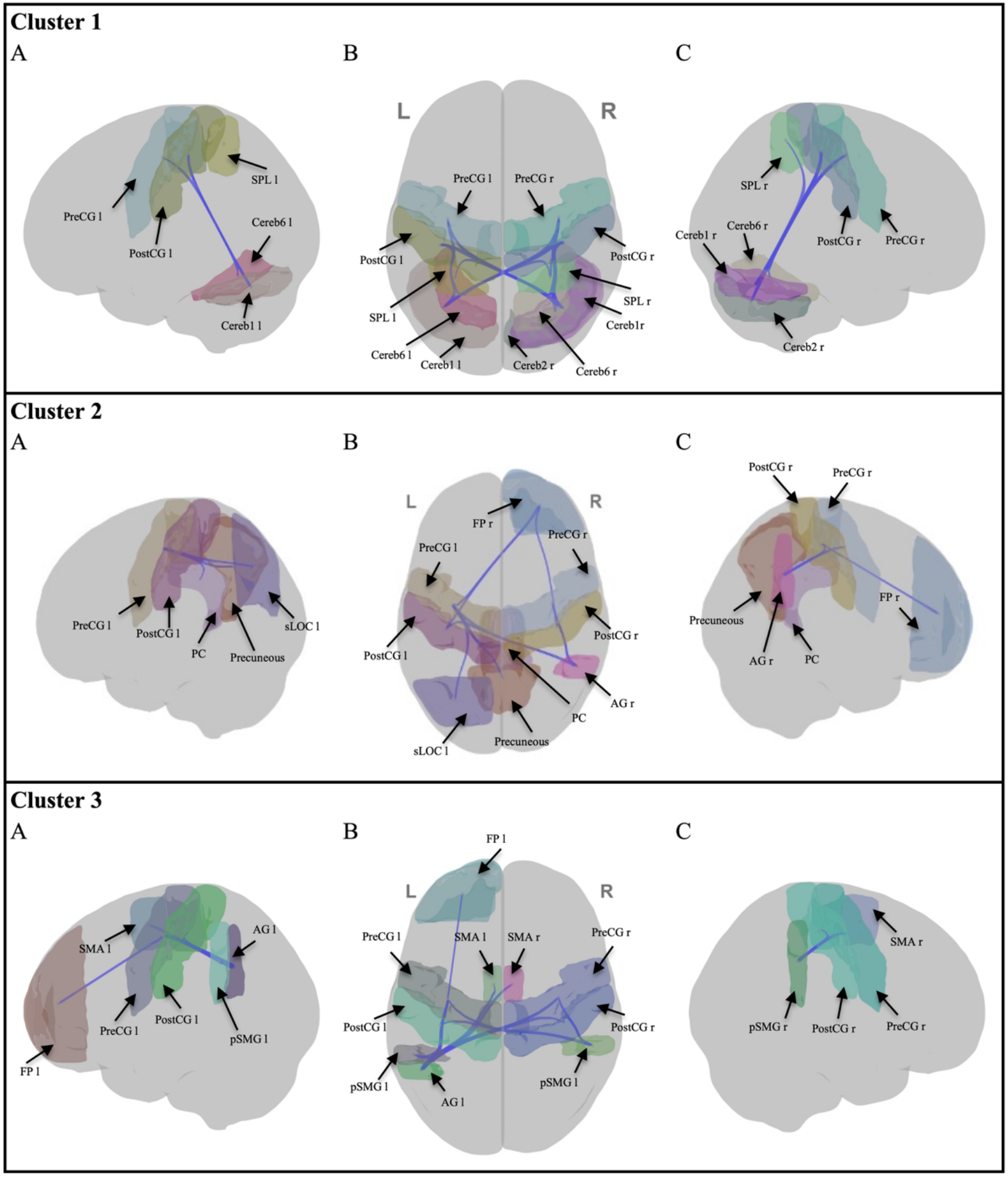
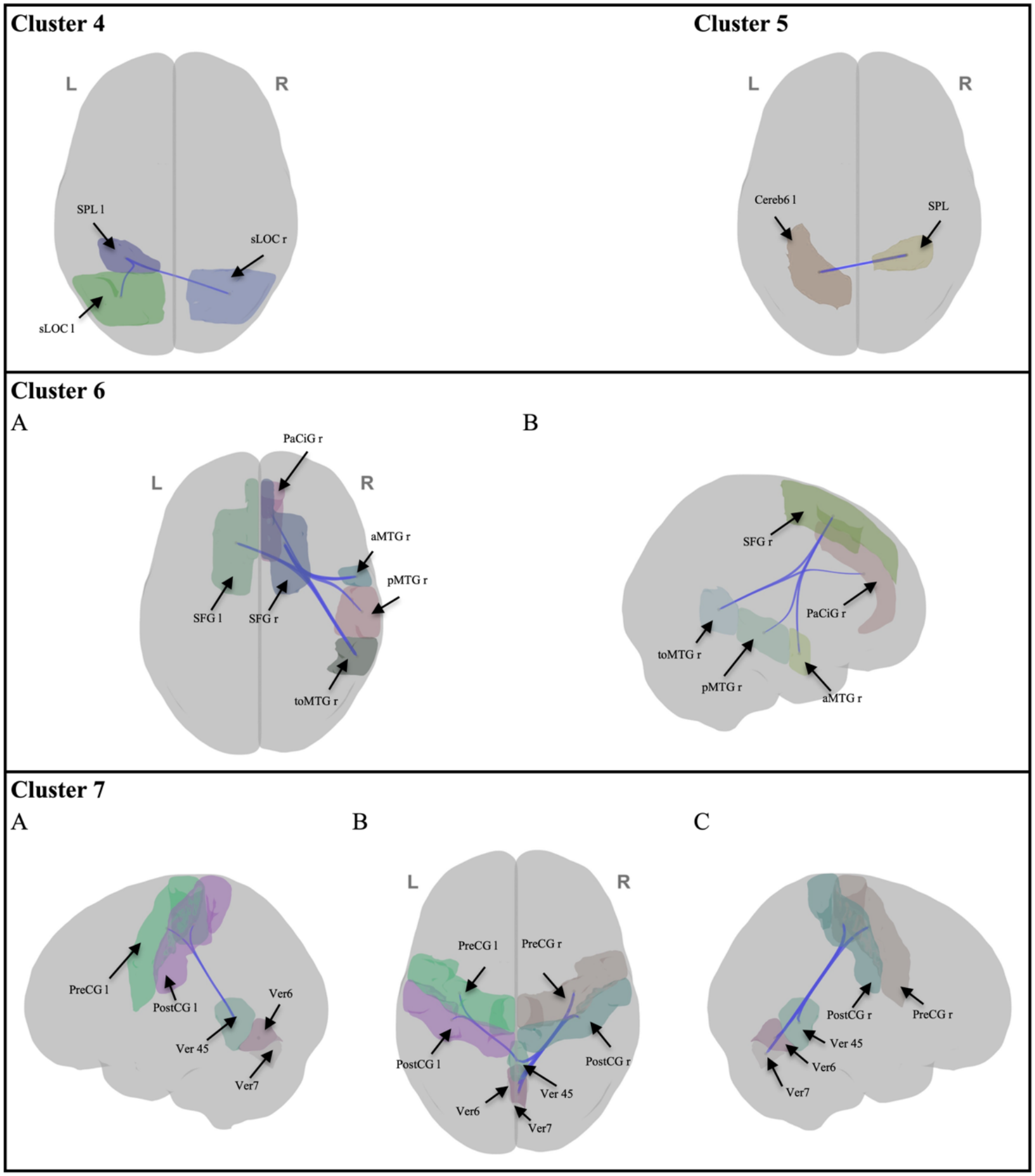
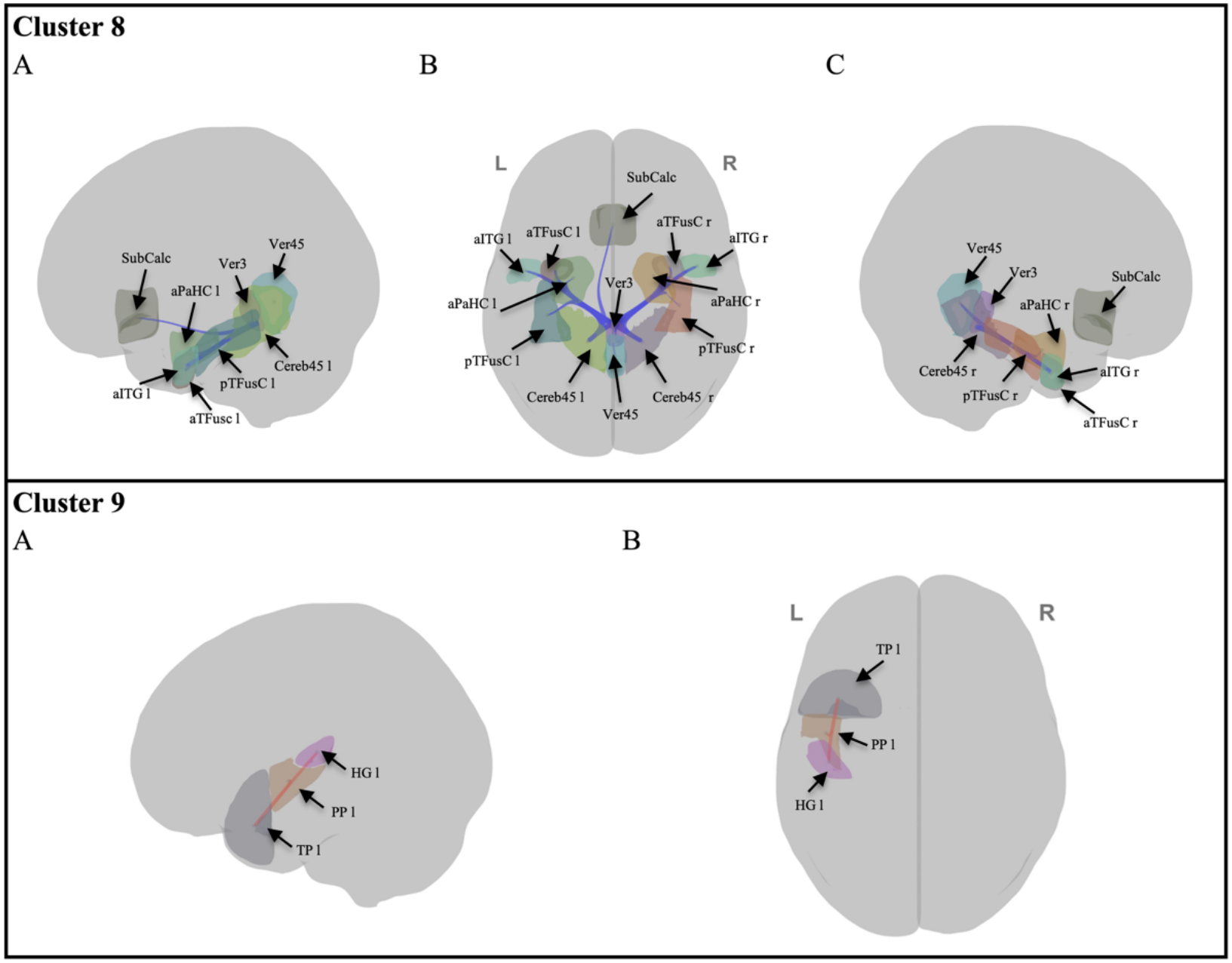
Relationship between age and functional connectivity associated with AV condition

Age-related decreases were identified among bilateral sensorimotor and superior parietal regions and cerebellar regions, including bilateral precentral gyri, bilateral postcentral gyri, bilateral superior parietal lobules, bilateral Cerebellum 1, left Cerebellum 2, and left Cerebellum 6 (Cluster1 A–C; TFCE = 123.02, *p*-FWE < 1 × 10⁻⁷); between bilateral sensorimotor regions and visual/higher-order association regions, including the bilateral precentral and postcentral gyri, left lateral occipital cortex, right frontal pole, posterior cingulate cortex, precuneus, and right angular gyrus (Cluster 2A-C; TFCE = 106.98, *p*-FWE = 0.001); and between bilateral sensorimotor regions and frontoparietal association regions, including the bilateral precentral and postcentral gyri, left frontal pole, bilateral posterior supramarginal gyri, and left angular gyrus (Cluster 3A-C; TFCE = 99.03, *p*-FWE = 0.001).

Additional age-related decreases were identified between the bilateral lateral occipital cortex and the left superior parietal lobule (Cluster 4, TFCE = 70.16, *p*-FWE = 0.019); between the right superior parietal lobule and left Cerebellum 6 (Cluster 5; TFCE = 65.97, *p*-FWE = 0.029); between the right middle temporal gyrus and higher-order frontal regions, including the bilateral superior frontal gyri and right paracingulate gyrus (Cluster 6A-B; TFCE = 65.16, *p*-FWE = 0.031); between bilateral precentral/postcentral gyri and vermal regions, including Vermis 4/5, Vermis 6, and Vermis 7 (Cluster 7A-C; TFCE = 62.95, *p*-FWE = 0.037); and among bilateral anterior inferior temporal gyri, bilateral anterior and posterior temporal fusiform cortices, bilateral anterior parahippocampal gyri, bilateral Cerebellum 4/5, Vermis 3, Vermis 4/5, and the subcallosal cortex (Cluster 8A-C; TFCE = 60.98, *p*-FWE = 0.048).

In contrast to these widespread age-related decreases, Cluster 9 showed significantly increased FC with increasing age during AV condition. This cluster involves increased FC among left Heschl’s gyrus, left planum polare, and the left temporal pole (Cluster 9A-B; TFCE = 60.69, *p*-FWE = 0.048). Cluster-level statistics for all nine significant clusters are provided in Table 2, and connection-level statistics are provided in Supplementary Table 2.

**Table 2.**
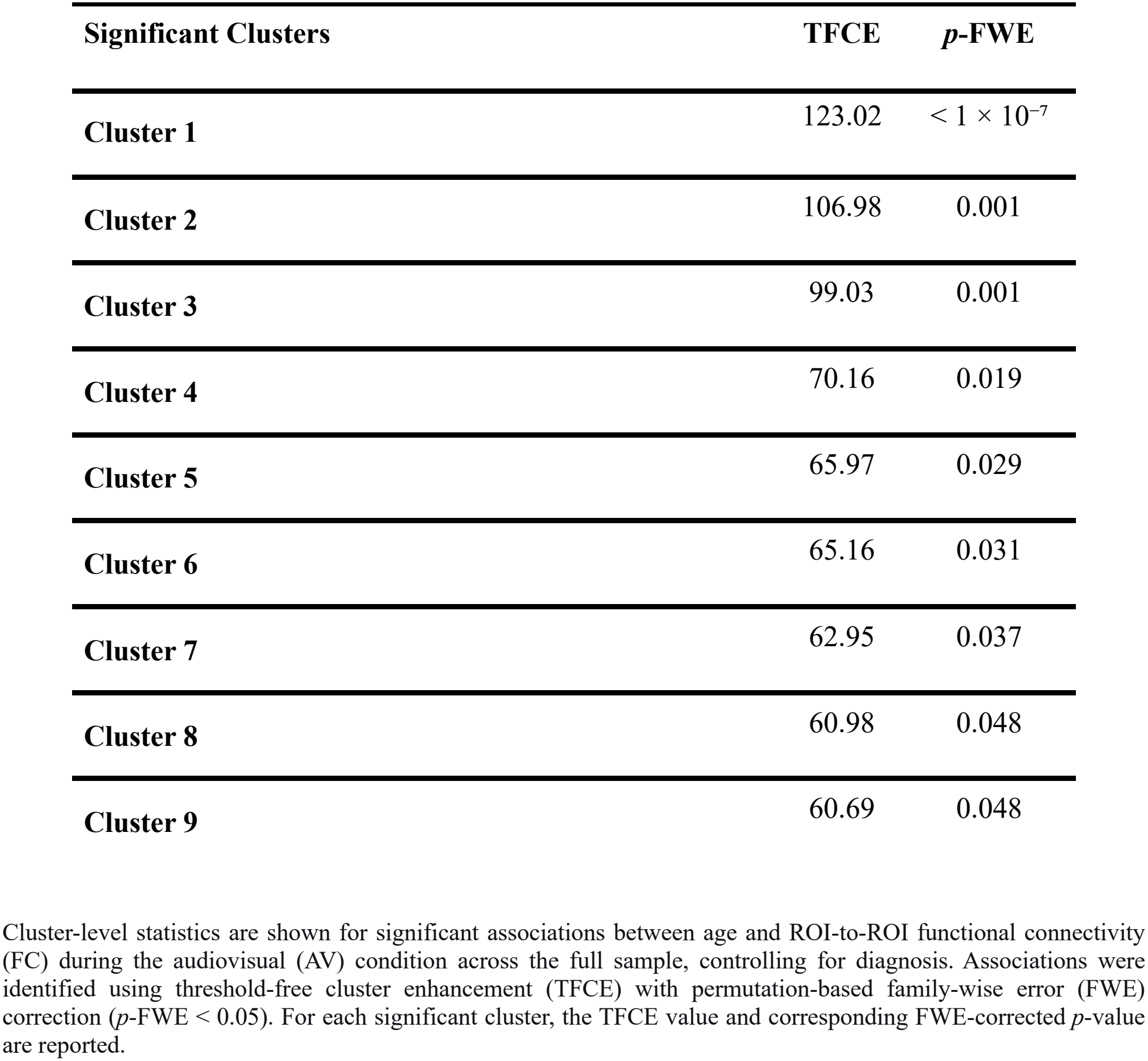
Cluster-level statistics for functional connectivity associated with age during the AV condition

### Effects of age and diagnosis in the Age-Matched ASD and TD Sample

Here we tested whether age-related FC patterns differed between ASD and TD participants. We examined the main effects of Age and Diagnosis on FC associated with AV-gain and AV conditions between age-matched TD and ASD subsamples. We did not find evidence for main effects or the Age × Diagnosis interaction in FC associated with AV-gain and AV processing.

### Effect of ASD symptom severity on functional connectivity during AV-gain and AV

We analyzed the associations between ASD symptom severity and FC during both the AV-gain and AV conditions. We tested the association between CSS symptoms scores and whole brain FC. We did not find significant associations between symptom severity and FC associated with AV-gain or AV condition.

## Discussion

The present study examined functional connectivity (FC) during naturalistic audiovisual speech perception and investigated its associations with autism diagnosis, age, and autism symptom severity. In TD adults, AV-gain was associated with increased FC between bilateral superior temporal and occipital regions, accompanied by decreased FC among medial occipital regions. Comparisons between age-matched TD and ASD participants revealed limited evidence of group differences. Although the primary cluster-level analyses did not identify significant group effects, an exploratory connection-level analysis revealed greater AV-gain-related FC between left Heschl’s gyrus and left precentral gyrus in TD participants. The most extensive findings concerned age-related variation in FC during audiovisual speech processing. Across the full sample, controlling for diagnosis, increasing age was associated with widespread decreases in FC involving sensorimotor, frontal, temporal, cerebellar, and higher-order association regions, alongside a localized increase in connectivity among left auditory and temporal regions. No significant Age × Diagnosis interactions or associations between FC and autism symptom severity were identified.

Together, these findings characterize the distributed functional organization associated with naturalistic audiovisual speech perception and suggest that age-related variation in FC is more prominent than diagnostic group differences in the present sample.

### Functional connectivity associated with audiovisual gain

In TD adults, the AV-gain contrast was associated with increased FC between bilateral superior temporal and occipital regions, consistent with evidence that audiovisual speech perception engages distributed sensory and multisensory processing systems (Nath & Beauchamp, 2011; Ross et al., 2022; Sommers, 2021). Occipital regions contribute to the processing of visual features and facial movements conveying articulatory information (Hall et al., 2005; Peelle et al., 2022), whereas posterior superior temporal regions have been implicated in the integration of auditory and visual speech information (Beauchamp et al., 2004; Nath & Beauchamp, 2011; Okada et al., 2013). Previous work has further demonstrated that functional interactions among these regions vary with the relative reliability of auditory and visual speech signals. Nath and Beauchamp (2011), for example, reported stronger connectivity between the superior temporal sulcus and auditory cortex when auditory speech was more reliable, and stronger connectivity with visual cortex when visual speech was more reliable. Similarly, Kim et al. (2015) observed increased coupling between anterior superior temporal and insular regions, as well as between premotor and visual regions, during congruent audiovisual speech relative to unimodal speech presentation.

In the present study, auditory and visual speech signals were presented without experimentally imposed degradation, and the auditory narrative was fully intelligible. The increased FC between superior temporal and occipital regions may therefore reflect greater functional coordination among regions involved in processing auditory speech and visual articulatory information when both sources are available. These findings extend previous observations of audiovisual enhancement in regional BOLD responses during naturalistic speech perception (Ross et al., 2022) by demonstrating corresponding differences in the temporal coordination of activity among distributed sensory and multisensory regions. However, because FC reflects statistical dependencies among regional BOLD signals, these findings do not establish the direction of neural interactions or the specific mechanisms underlying audiovisual integration.

In addition to increased FC between superior temporal and occipital regions, AV-gain was associated with decreased FC among medial occipital regions, including early and extrastriate visual areas. Although unexpected, this finding suggests that the addition of visual speech information does not uniformly increase connectivity among regions involved in audiovisual processing. Instead, audiovisual speech perception may be associated with selective increases and decreases in functional coordination across different parts of the processing network. Electrophysiological studies provide some indirect context for this interpretation. Akdogan et al. (2025) reported stronger localized occipital and parieto-occipital connectivity during visual-only motion processing, whereas audiovisual processing was associated with stronger long-range posterior–frontal connectivity. Similarly, Kumar et al. (2016) observed increased global gamma-band coherence alongside decreased alpha- and beta-band coherence during trials eliciting the McGurk illusion. Although these findings illustrate that audiovisual processing can involve both increases and decreases in neural synchronization, the electrophysiological measures and experimental contrasts differ substantially from those used in the present study. Thus, the functional significance of reduced FC among medial occipital regions remains uncertain.

### Functional connectivity differences between ASD and TD participants

Comparisons between ASD and TD participants provided limited evidence for differences in FC associated with audiovisual speech processing. This finding is broadly consistent with previous activation-based analyses using the same naturalistic narrative paradigm, which identified relatively few group differences in regions traditionally associated with audiovisual speech integration (Ross et al., 2024). Although behavioral and electrophysiological studies have reported reduced multisensory facilitation and differences in audiovisual integration in ASD (Brandwein et al., 2013; Foxe et al., 2015; Irwin et al., 2023; Irwin et al., 2011; Megnin et al., 2012; Woynaroski et al., 2013), these differences were not accompanied by widespread group differences in FC in the present study.

The only significant group difference emerged in an exploratory connection-level analysis, which revealed greater AV-gain-related FC between left Heschl’s gyrus and left precentral gyrus in TD participants. This finding is of potential interest because it involves regions associated with auditory processing and speech-related motor representations. Motor theories of speech perception propose that articulatory representations contribute to the perception of speech sounds (Galantucci, 2006; Liberman & Mattingly, 1985), whereas dual-stream models emphasize auditory–motor mappings without assuming that motor representations are necessary for ordinary speech comprehension (Hickok & Poeppel, 2004). Neuroimaging evidence further suggests that speech-related motor regions may contribute to audiovisual speech perception, particularly through interactions between auditory and articulatory representations (Skipper et al., 2007).

From this perspective, the stronger FC between left Heschl’s gyrus and left precentral gyrus in TD participants may reflect differences in the functional coordination of auditory and articulatory-motor systems during audiovisual speech perception. However, this interpretation remains speculative. The effect was limited to a single connection identified in a secondary exploratory analysis and does not establish differences in sensorimotor integration or speech-processing efficiency between groups.

The limited group differences may also reflect characteristics of the experimental paradigm. Unlike tasks that emphasize ambiguous or degraded speech signals, the present study used a continuous narrative with clearly intelligible auditory speech. Under these conditions, the contribution of visual articulatory information to speech recognition may have been relatively limited, potentially reducing sensitivity to group differences in audiovisual integration. In ASD potential deficits in AV speech processing may emerge when listening conditions are challenging (Foxe et al., 2015).

Furthermore, naturalistic narratives engage multiple processes, including attention, semantic comprehension, and social information processing, which may contribute to FC patterns beyond those specifically associated with audiovisual speech integration. These considerations suggest that the absence of widespread group differences should not be interpreted as evidence that audiovisual speech processing is unaffected in ASD.

### Age-related differences in functional connectivity during audiovisual speech processing

The most extensive findings of the present study concerned age-related differences in FC during audiovisual speech perception. Across the full sample, increasing age was associated with widespread decreases in connectivity among sensorimotor, frontal, temporal, cerebellar, and higher-order association regions, accompanied by a localized increase in connectivity among left Heschl’s gyrus, planum polare, and an anterior temporal region. This pattern may reflect age-related changes in the functional organization of networks supporting audiovisual speech processing, characterized by reduced coupling among distributed systems alongside increased connectivity within a more circumscribed left auditory–temporal network.

This interpretation is broadly consistent with developmental accounts of functional brain organization. The interactive specialization framework proposes that cortical regions acquire increasingly specialized functional roles through changing interactions with other brain regions (Johnson, 2001, 2011). Developmental neuroimaging studies have likewise documented changes in functional network organization involving differentiation among functional systems and changes in within- and between-network connectivity (Baum et al., 2017; Fair et al., 2009; Fair et al., 2007; Sherman et al., 2014; Tooley et al., 2022). Within this framework, the widespread age-related decreases in FC observed in the present study may reflect a transition from relatively extensive functional coupling among distributed regions toward a more differentiated organization of networks engaged during audiovisual speech perception. The concurrent increase in connectivity among left auditory and temporal regions is compatible with this interpretation, suggesting that age-related changes in functional coordination are not uniform across the network. Nevertheless, reduced FC does not itself establish greater functional specialization, and the present cross-sectional findings cannot determine whether these differences reflect developmental changes within individuals.

The anatomical distribution of these age-related effects may also be considered in relation to sensorimotor and dual-stream models of speech processing. Sensorimotor accounts emphasize interactions between auditory speech representations and articulatory systems (Galantucci, 2006; Liberman & Mattingly, 1985), whereas the dual-stream framework distinguishes a dorsal pathway involved in auditory–motor integration from a ventral pathway supporting the mapping of speech sounds onto linguistic meaning (Hickok & Poeppel, 2004). Several regions exhibiting age-related decreases in FC overlapped with sensorimotor and frontal regions associated with dorsal-stream processing (Figure 4, Clusters 1–3). In contrast, the localized increase in connectivity among left Heschl’s gyrus, planum polare, and anterior temporal cortex (Figure 4, Cluster 9) involved regions associated with auditory and higher-order speech processing. Together, these findings may indicate age-related changes in the coordination of systems supporting auditory, articulatory, and linguistic processing. Evidence suggests that articulatory-motor systems provide additional support under challenging listening conditions (D’Ausilio et al., 2009; Meister et al., 2007; Peelle, 2018; Szenkovits et al., 2012), while visual articulatory information can facilitate speech perception by providing predictive constraints (Peelle & Sommers, 2015). Similarly, younger individuals may rely more strongly on sensorimotor systems while auditory and linguistic representations are still developing. As these representations mature, the need for supplementary sensorimotor support may diminish, potentially accounting for the observed age-related decreases in FC involving dorsal speech-related regions. The concurrent increase in connectivity among left Heschl’s gyrus, planum polare, and neighboring temporal regions may reflect greater coordination within auditory speech-processing systems. Together, these findings raise the possibility that younger individuals rely more strongly on supplementary sensorimotor processing during ordinary speech perception, whereas with maturation, such contributions may become less necessary under favorable listening conditions. However, as the observed FC patterns do not directly establish changes in reliance on articulatory information or a developmental shift from dorsal to ventral speech processing, these considerations are speculative.

Age-related decreases in FC involving cerebellar regions may represent an additional aspect of these changes in functional organization. Specifically, age was associated with decreased FC between parts of cerebellum and cortical regions that overlapped with both streams of speech processing. Although traditionally associated with sensorimotor functions, the cerebellum has increasingly been implicated in higher-order language processing, including semantic integration, conceptual representations, and prediction (D’Mello et al., 2017; Gatti et al., 2020; LeBel et al., 2021). More recently, Casto et al. (2026) identified a posterior cerebellar region exhibiting selective responses to linguistic stimuli, particularly meaningful sentences, as well as preferential FC with left-hemisphere cortical language regions. These findings raise the possibility that the age-related decreases in cerebellar connectivity observed here reflect changes in its coordination with both streams of speech processing. However, the present results do not establish the specific functional contributions of the cerebellar regions involved, and no corresponding age-related increases in connectivity between cerebellar and cortical language regions were observed.

Importantly, significant age-related effects were identified during audiovisual speech processing but not for AV-gain. This distinction suggests that the observed age associations may reflect changes in the broader functional organization of networks engaged during continuous narrative perception, rather than developmental changes specific to the integration of auditory and visual speech information. Because naturalistic audiovisual narratives simultaneously engage perceptual, linguistic, attentional, and higher-order cognitive processes, the present findings cannot determine which of these processes account for the observed age-related differences in FC.

An additional consideration is the relatively wide and unevenly distributed age range of the sample. The observed age-related differences in FC may reflect distinct processes operating at different developmental stages rather than a uniform pattern of change across the lifespan. Consequently, the observed age effects should not be interpreted as evidence of a single, continuous developmental trajectory.

### Age-related connectivity differences in ASD and TD participants

We did not observe significant Age × Diagnosis interactions for FC associated with either AV-gain or audiovisual speech processing. Although FC during audiovisual processing varied significantly with age across the full sample, after accounting for diagnosis the present analyses provided no significant evidence that these associations differed between ASD and TD participants. This finding does not establish that the groups follow equivalent developmental trajectories, particularly given the limitations of cross-sectional analyses and the statistical sensitivity required to detect interactions. Rather, the results indicate that age-related variation in FC was detectable across diagnostic groups, while potential ASD-specific differences in these associations remain unresolved. Longitudinal studies are needed to determine how FC patterns change within individuals and whether these changes differ by diagnosis.

### Associations between functional connectivity and autism symptom severity

Finally, we examined whether autism symptom severity was associated with FC related to AV-gain or audiovisual speech processing. No significant associations were identified. This finding contrasts with our previous activation-based analysis of the same dataset, which reported negative associations between symptom severity and BOLD responses associated with AV-gain in dorsal speech-language regions (Ross et al., 2026). However, those effects were identified in exploratory analyses using a more permissive statistical threshold and did not survive stringent correction for multiple comparisons.

The absence of significant FC associations should therefore be interpreted cautiously. Whole-brain ROI-to-ROI analyses involve a large number of statistical comparisons, potentially limiting sensitivity to subtle or spatially restricted effects, particularly in modestly sized samples. Moreover, regional BOLD responses and FC characterize different aspects of brain function, and associations observed in one measure need not be reflected in the other. Future studies using larger samples and hypothesis-driven analyses of specific speech-processing networks may help clarify whether individual differences in autism symptom severity are associated with functional coordination during audiovisual speech perception.

### Limitations

Several limitations should be considered when interpreting the present findings. First, the cross-sectional design precludes conclusions about developmental changes within individuals. Although age-related differences in FC may reflect developmental variation in functional brain organization, longitudinal data are required to establish developmental trajectories. Second, the sensitivity to diagnostic group differences and Age × Diagnosis interactions may have been limited by sample size, particularly given the large number of connections evaluated in the whole-brain ROI-to-ROI analyses. Accordingly, the absence of significant effects should not be interpreted as evidence for equivalent functional organization across groups. Third, FC derived from BOLD signals reflects temporal correlations rather than direct neural interactions and may be influenced by shared stimulus-driven responses, particularly during continuous naturalistic stimulation. Finally, the use of clearly intelligible auditory speech may have reduced the sensitivity of the paradigm to differences in audiovisual integration that become more apparent under challenging listening conditions. These considerations highlight the need for larger longitudinal studies incorporating complementary behavioral measures and experimental manipulations of audiovisual speech reliability and temporal correspondence.

## Conclusion

The present study characterized FC during naturalistic audiovisual speech perception and examined its associations with autism diagnosis, age, and autism symptom severity. In TD adults, AV-gain was associated with increased FC between superior temporal and occipital regions, alongside decreased connectivity among medial occipital regions. Although the primary analyses revealed no significant diagnostic group differences, an exploratory analysis identified greater AV-gain-related connectivity between left auditory and precentral regions in TD participants. The most extensive findings were age-related decreases in FC across distributed sensorimotor, cerebellar, temporal and higher-order association regions, accompanied by a localized increase in connectivity within left auditory–temporal regions. These findings are compatible with age-related differentiation in the functional organization of networks engaged during audiovisual narrative processing, although the underlying mechanisms remain uncertain. No significant differences in age-related FC associations between ASD and TD participants, or associations with autism symptom severity, were identified. Together, these results highlight age-related variation in the functional organization of networks supporting naturalistic audiovisual speech perception and underscore the need for longitudinal studies to clarify its developmental significance.

