## Supplemental Table 1 for "Age-Related Changes in Functional Connectivity During Audiovisual Narrative Speech Perception in Typical Development and Autism Spectrum Disorder"

**Table S1.** Significant functional connectivity associated with AV-gain in TD adults.

| ROI Pair | TFCE | *p*-FWE | T(42) | *P* (unc) |
| --- | --- | --- | --- | --- |
| **Cluster 1** | 317.19 | $< 1 \times 10^{-7}$ | | |
| Posterior Superior Temporal Gyrus L – Lateral Occipital Cortex, inferior division L | | | 7.01 | $< 1 \times 10^{-7}$ |
| Posterior Superior Temporal Gyrus R – Lateral Occipital Cortex, inferior division L | | | 6.66 | $< 1 \times 10^{-7}$ |
| Heschl’s Gyrus Right - Lateral Occipital Cortex, inferior division L | | | 6.44 | $< 1 \times 10^{-7}$ |
| Planum Temporale L – Occipital Pole L | | | 6.11 | $< 1 \times 10^{-7}$ |
| Posterior Superior Temporal Gyrus R – Occipital Pole L | | | 6.06 | $< 1 \times 10^{-7}$ |
| Heschl’s Gyrus R – Occipital Pole L | | | 6.03 | $< 1 \times 10^{-7}$ |
| Planum Temporale R– Occipital Pole L | | | 5.84 | $1 \times 10^{-6}$ |
| anterior Posterior Temporal Gyrus R –Lateral Occipital Cortex, inferior division L | | | 5.68 | $1 \times 10^{-6}$ |
| Planum Temporale L – Lateral Occipital Cortex, inferior division L | | | 5.63 | $1 \times 10^{-6}$ |
| Heschl’s Gyrus L – Occipital Pole L | | | 5.63 | $1 \times 10^{-6}$ |
| Posterior Superior Temporal Gyrus L – Lateral Occipital Cortex, inferior division L | | | 5.56 | $2 \times 10^{-6}$ |
| Heschl’s Gyrus R – Occipital Pole R | | | 5.55 | $2 \times 10^{-6}$ |
| Posterior Superior Temporal Gyrus L – Occipital Pole L | | | 5.54 | $2 \times 10^{-6}$ |
| Posterior Superior Temporal Gyrus R – Occipital Pole R | | | 5.50 | $2 \times 10^{-6}$ |
| Planum Temporale R –Lateral Occipital Cortex, inferior division L | | | 5.50 | $2 \times 10^{-6}$ |

| **ROI Pair** | **TFCE** | ***p*-FWE** | **T(42)** | ***P* (unc)** |
| --- | --- | --- | --- | --- |
| Planum Temporale L – Occipital Pole R | | | 5.39 | $3 \times 10^{-6}$ |
| Planum Polare L – Lateral Occipital Cortex, inferior division R | | | 5.29 | $4 \times 10^{-6}$ |
| Posterior Superior Temporal Gyrus R – Lateral Occipital Cortex, inferior division R | | | 5.24 | $5 \times 10^{-6}$ |
| Planum Temporale R – Lateral Occipital Cortex, inferior division R | | | 5.21 | $5 \times 10^{-6}$ |
| Heschl’s Gyrus L – Occipital Pole R | | | 5.11 | $7 \times 10^{-6}$ |
| Anterior Superior Temporal Gyrus R – Lateral Occipital Cortex, inferior division R | | | 5.10 | $8 \times 10^{-6}$ |
| Anterior Superior Temporal Gyrus R – Occipital Pole L | | | 5.08 | $8 \times 10^{-6}$ |
| Planum Temporale R – Occipital Pole R | | | 5.03 | $8 \times 10^{-6}$ |
| Planum Polare R – Lateral Occipital Cortex, inferior division L | | | 4.99 | $1.1 \times 10^{-5}$ |
| Posterior Superior Temporal Gyrus L – Occipital Pole R | | | 4.96 | $1.2 \times 10^{-5}$ |
| Anterior Superior Temporal Gyrus R – Occipital Pole R | | | 4.89 | $1.5 \times 10^{-5}$ |
| Planum Polare R – Occipital Pole L | | | 4.84 | $1.8 \times 10^{-5}$ |
| Heschl’s Gyrus R –Lateral Occipital Cortex, inferior division R | | | 4.82 | $1.9 \times 10^{-5}$ |
| Anterior Superior Temporal Gyrus L – Occipital Pole R | | | 4.76 | $2.3 \times 10^{-5}$ |
| Heschl’s Gyrus L – Lateral Occipital Cortex, inferior division L | | | 4.71 | $2.7 \times 10^{-5}$ |
| Anterior Superior Temporal Gyrus L – Occipital Pole L | | | 4.62 | $3.7 \times 10^{-5}$ |
| Anterior Superior Temporal Gyrus L – Lateral Occipital Cortex, inferior division R | | | 4.41 | $7.0 \times 10^{-5}$ |

| **ROI Pair** | **TFCE** | ***p*-FWE** | **T(42)** | ***P* (unc)** |
| --- | --- | --- | --- | --- |
| Anterior Superior Temporal Gyrus L – Lateral Occipital Cortex, inferior division L | | | 4.32 | $9.2 \times 10^{-5}$ |
| Planum Polare R – Lateral Occipital Cortex, inferior division R | | | 4.29 | $1.02 \times 10^{-4}$ |
| Planum Polare R – Occipital Pole R | | | 4.05 | $2.16 \times 10^{-4}$ |
| Heschl's Gyrus L – Lateral Occipital Cortex, inferior division R | | | 3.87 | $3.7 \times 10^{-4}$ |
| Posterior Superior Temporal Gyrus L – Occipital Fusiform Gyrus L | | | 3.55 | $9.63 \times 10^{-4}$ |
| Planum Temporale R – Occipital Fusiform Gyrus L | | | 3.47 | 0.0012 |
| Anterior Superior Temporal Gyrus R –Occipital Fusiform Gyrus L | | | 3.45 | 0.0013 |
| Planum Polare L –Lateral Occipital Cortex, inferior division L | | | 3.37 | 0.0016 |
| Heschl’s Gyrus R - Occipital Fusiform Gyrus L | | | 3.27 | 0.0022 |
| Planum Temporale L - Occipital Fusiform Gyrus L | | | 3.11 | 0.0034 |
| Heschl’s Gyrus L - Occipital Fusiform Gyrus L | | | 2.86 | 0.0065 |
| Planum Temporale R – Occipital Fusiform Gyrus R | | | 2.75 | 0.0088 |
| Planum Polare L – Occipital Pole L | | | 2.70 | 0.01 |
| Posterior Superior Temporal Gyrus L –Occipital Fusiform Gyrus L | | | 2.51 | 0.16 |
| Anterior Superior Temporal Gyrus R – Occipital Fusiform Gyrus R | | | 2.48 | 0.17 |
| **ROI Pair** | **TFCE** | ***p*-FWE** | **T(42)** | ***P* (unc)** |
| **Cluster 2** | 81.88 | 0.02 | | |

| **ROI Pair** | **TFCE** | ***p*-FWE** | **T(42)** | ***P* (unc)** |
| --- | --- | --- | --- | --- |
| Central Operculum R – Occipital Pole L | | | 4.62 | $3.6 \times 10^{-5}$ |
| Central Operculum R – Occipital Pole R | | | 3.98 | $2.66 \times 10^{-4}$ |
| **Cluster 3** | 73.14 | 0.037 | | |
| Central Operculum R – Lateral Occipital Cortex, inferior division L | | | 4.27 | $1.1 \times 10^{-4}$ |
| **Cluster 4** | 71.33 | 0.042 | | |
| Lingual Gyrus L – Intracalcarine Cortex L | | | -4.30 | $1.01 \times 10^{-4}$ |
| Lingula Gyrus R – Intracalcarine Cortex L | | | -4.29 | $1.01 \times 10^{-4}$ |
| Lingual Gyrus R – Intracalcarine Cortex R | | | -3.95 | $2.94 \times 10^{-4}$ |
| Lingual Gyrus R – Supracalcarine Cortex R | | | -3.88 | $3.59 \times 10^{-4}$ |
| Lingual Gyrus R – Supracalcarine Cortex L | | | -3.41 | 0.0015 |
| Intracalcarine Cortex R – Cuneal L | | | -3.38 | 0.0016 |
| Lingual Gyrus L – Supracalcarine R | | | -3.13 | 0.0032 |
