## Supplemental Table 2 for "Age-Related Changes in Functional Connectivity During Audiovisual Narrative Speech Perception in Typical Development and Autism Spectrum Disorder"

**Table S2.** Significant functional connectivity associated with age during the AV condition across the full sample, controlling for diagnosis

| **ROI Pair** | **TFCE** | ***p*-FWE** | **T(96)** | ***P* (unc)** |
| --- | --- | --- | --- | --- |
| **Cluster 1** | 123.02 | $< 1 \times 10^{-7}$ | | |
| Precentral Gyrus R – Cereb1 L | | | -4.93 | $3 \times 10^{-6}$ |
| Postcentral Gyrus R – Cereb1 L | | | -4.51 | $1.9 \times 10^{-5}$ |
| Postcentral Gyrus L – Cereb6 R | | | -4.44 | $2.4 \times 10^{-5}$ |
| Postcentral Gyrus R –Cereb6 L | | | -4.34 | $3.5 \times 10^{-5}$ |
| Postcentral Gyrus L – Cereb6 L | | | -4.34 | $3.5 \times 10^{-5}$ |
| Precentral Gyrus L – Cereb1 L | | | -4.19 | $6.2 \times 10^{-5}$ |
| Postcentral Gyrus R – Cereb6 R | | | -4.10 | $8.6 \times 10^{-5}$ |
| Postcentral Gyrus R – Cereb2 L | | | -4.06 | $1.01 \times 10^{-4}$ |
| Postcentral Gyrus R – Cereb1 R | | | -3.97 | $1.41 \times 10^{-4}$ |
| Postcentral Gyrus L – Cereb1 L | | | -3.95 | $1.15 \times 10^{-4}$ |
| Precentral Gyrus R – Cereb1 R | | | -3.70 | $3.61 \times 10^{-4}$ |
| Superior Parietal Lobule L – Cereb1 R | | | -3.61 | $4.89 \times 10^{-4}$ |
| Precentral Gyrus L- Cereb1 R | | | -3.60 | $5.05 \times 10^{-4}$ |
| Superior Parietal Lobule R – Cereb1 R | | | -3.56 | $5.88 \times 10^{-4}$ |
| Precentral Gyrus R – Cereb6 L | | | -3.28 | 0.0014 |

| **ROI Pair** | **TFCE** | ***p*-FWE** | **T(96)** | ***P* (unc)** |
| --- | --- | --- | --- | --- |
| Precentral Gyrus R – Cereb2 r | | | -3.25 | 0.0016 |
| Precentral Gyrus L – Cereb6 R | | | -3.24 | 0.0016 |
| Postcentral Gyrus L – Cereb1 R | | | -3.16 | 0.002 |
| Superior Parietal Lobule R – Cereb1 L | | | -3.03 | 0.003 |
| Precentral Gyrus R – Cereb6 R | | | -2.99 | 0.0035 |

| **ROI Pair** | **TFCE** | ***p*-FWE** | **T(42)** | ***P* (unc)** |
| --- | --- | --- | --- | --- |
| **Cluster 2** | 106.98 | 0.001 | | |
| Precentral Gyrus L – Angular Gyrus R | | | -4.84 | $5 \times 10^{-6}$ |
| Precentral Gyrus L – Frontal Pole R | | | -4.62 | $1.2 \times 10^{-5}$ |
| Precentral Gyrus L – Posterior Cingulate | | | -4.17 | $6.6 \times 10^{-5}$ |
| Precentral Gyrus R – Angular Gyrus R | | | -4.14 | $7.6 \times 10^{-5}$ |
| Postcentral Gyrus R – Angular Gyrus R | | | -4.04 | $1.09 \times 10^{-4}$ |
| Precentral Gyrus L – Lateral Occipital Cortex, superior division right | | | -3.77 | $2.84 \times 10^{-4}$ |
| Postcentral Gyrus L – Angular Gyrus R | | | -3.68 | $3.83 \times 10^{-4}$ |
| Postcentral Gyrus L – Frontal Pole R | | | -3.40 | $5.35 \times 10^{-4}$ |
| Postcentral Gyrus r – Frontal Pole R | | | -3.32 | 0.0013 |
| Precentral Gyrus L – Precuneus | | | -3.27 | 0.0015 |

| ROI Pair | TFCE | *p*-FWE | T(96) | *P* (unc) |
| --- | --- | --- | --- | --- |
| **Cluster 3** | 99.03 | 0.001 | | |
| Precentral Gyrus L – Angular Gyrus L | | | -4.92 | $4 \times 10^{-6}$ |
| Postcentral Gyrus L – Angular Gyrus L | | | -4.16 | $6.9 \times 10^{-5}$ |
| Precentral Gyrus L – Supramarginal Gyrus, posterior division left | | | -4.13 | $7.7 \times 10^{-5}$ |
| Precentral Gyrus R – Angular Gyrus L | | | -3.79 | $3.56 \times 10^{-4}$ |
| Postcentral Gyrus L –Supramarginal Gyrus, posterior division left | | | -3.66 | $4.09 \times 10^{-4}$ |
| Supplementary Motor Area R – Angular Gyrus L | | | -3.57 | $5.54 \times 10^{-4}$ |
| Postcentral Gyrus R – Angular Gyrus L | | | -3.50 | $7.0 \times 10^{-4}$ |
| Postcentral Gyrus L –Supramarginal Gyrus, posterior division left | | | -3.23 | 0.0017 |
| Postcentral Gyrus L – Frontal Pole L | | | -3.10 | 0.0025 |
| Supplementary Motor Area L – Angular Gyrus L | | | -3.09 | 0.0027 |
| Precentral Gyrus R – Supramarginal Gyrus, posterior division right | | | -3.01 | 0.0033 |
| Precentral Gyrus R – Supramarginal Gyrus, posterior division right | | | -3.00 | 0.0035 |
| Precentral Gyrus R - Supramarginal Gyrus, posterior division left | | | -2.98 | 0.0036 |
| **Cluster 4** | 70.16 | 0.019 | | |
| Superior Parietal Lobule L – Lateral Occipital Cortex, superior division Right | | | -4.04 | $1.08 \times 10^{-4}$ |
| Superior Parietal Lobule L – Lateral Occipital Cortex, superior division Left | | | -3.88 | $1.92 \times 10^{-4}$ |

| ROI Pair | TFCE | $p$-FWE | T(96) | $P$ (unc) |
|---|---|---|---|---|
| **Cluster 5** | 65.97 | 0.029 | | |
| Superior Parietal Lobule R– Cereb6 L | | | -4.02 | $1.15 \times 10^{-4}$ |
| **Cluster 6** | 65.16 | 0.031 | | |
| Superior Frontal Gyrus R – Middle Temporal Gyrus, temporooccipital part Right | | | -4.63 | $1.1 \times 10^{-5}$ |
| Superior Frontal Gyrus L – Middle Temporal Gyrus, temporooccipital part Right | | | -4.09 | $8.9 \times 10^{-5}$ |
| Superior Frontal Gyrus R – Middle Temporal Gyrus, posterior division Right | | | -3.46 | $8.09 \times 10^{-4}$ |
| Superior Frontal Gyrus R – Middle Temporal Gyrus, anterior division Right | | | -3.40 | $9.74 \times 10^{-4}$ |
| Superior Frontal Gyrus L – Middle Temporal Gyrus, anterior division Right | | | -2.76 | 0.0070 |
| Paracingulate Gyrus R – Middle Temporal Gyrus, temporooccipital part Right | | | -2.56 | 0.012 |
| **Cluster 7** | 62.95 | 0.037 | | |
| Postcentral Gyrus R – Vermis 6 | | | -3.93 | $1.61 \times 10^{-4}$ |
| Precentral Gyrus L – Vermis 45 | | | -3.76 | $2.95 \times 10^{-4}$ |
| Postcentral Gyrus R – Vermis 45 | | | -3.43 | $9.04 \times 10^{-4}$ |
| Postcentral Gyrus L – Vermis 45 | | | -3.22 | 0.0018 |
| Postcentral Gyrus R – Vermis 7 | | | -3.21 | 0.0018 |
| Precentral Gyrus R – Vermis 45 | | | -3.04 | 0.0031 |
| Precentral Gyrus R – Vermis 7 | | | -3.03 | 0.0031 |

| **ROI Pair** | **TFCE** | ***p*-FWE** | **T(96)** | ***P* (unc)** |
|---|---|---|---|---|
| Precentral Gyrus R – Vermis 6 | | | -2.93 | 0.0042 |
| **Cluster 8** | 60.98 | 0.048 | | |
| Parahippocampal Gyrus, anterior division Right – Cereb45 L | | | -4.54 | $1.6 \times 10^{-5}$ |
| Parahippocampal Gyrus, anterior division Left – Cereb45 L | | | -4.21 | $5.8 \times 10^{-5}$ |
| Temporal Fusiform Cortex, anterior division Left – Cereb45 L | | | -3.73 | $3.22 \times 10^{-4}$ |
| Temporal Fusiform Cortex, anterior division Right – Cereb45 L | | | -3.57 | $5.65 \times 10^{-4}$ |
| Inferior Temporal Gyrus, anterior division Right – Cereb45 L | | | -3.29 | 0.0014 |
| Inferior Temporal Gyrus, anterior division left – Cereb45 L | | | -3.26 | 0.0015 |
| Temporal Fusiform Cortex, anterior division Right – Cereb45 R | | | -3.06 | 0.0029 |
| Parahippocampal Gyrus, anterior division Left – Cereb45 R | | | -2.43 | 0.017 |
| Temporal Fusiform Cortex, anterior division Right – Cereb45 R | | | -2.29 | 0.024 |
| Parahippocampal Gyrus, posterior division Left – Cereb45 L | | | -2.03 | 0.045 |
| Inferior Temporal Gyrus, anterior division Left – Cereb45 R | | | -1.98 | 0.05 |
| Temporal Fusiform Cortex, posterior division Right – Cereb45 L | | | -1.98 | 0.05 |
| Parahippocampal Gyrus, anterior division Right – Cereb45 R | | | -1.80 | 0.076 |
| Inferior Temporal Gyrus, anterior division Right – Cereb45 R | | | -1.72 | 0.088 |
| Inferior Temporal Gyrus, anterior division Right – Vermis 45 | | | -1.67 | 0.099 |

| **ROI Pair** | **TFCE** | ***p*-FWE** | **T(96)** | ***P* (unc)** |
| --- | --- | --- | --- | --- |
| Temporal Fusiform Cortex, posterior division Right – Cereb45 R | | | -1.60 | 0.11 |
| Temporal Fusiform Cortex, anterior division Left – Vermis 3 | | | -1.43 | 0.15 |
| Subcallosal Cortex – Cereb45 L | | | -1.28 | 0.20 |
| **Cluster 9** | 60.69 | 0.048 | | |
| Temporal Planum L – Planum Ploare | | | 4.23 | $5.4 \times 10^{-5}$ |
| Temporal Planum L – Heschl’s Gyrus | | | 3.58 | $5.4 \times 10^{-4}$ |
